# Predictable genomic architecture of anaerobic nitrogen loss and retention in marine lakes

**DOI:** 10.64898/2026.12.12.773588

**Authors:** Jemma Fadum, Emily Zakem, Frank Gutierrez, J. Michael Beman

## Abstract

In low oxygen environments, anaerobic metabolisms dictate the balance between inorganic nitrogen (N) loss and retention. This balance has numerous implications for aquatic ecosystems such as changes in primary productivity and greenhouse gas forcings. Theory suggests that organic matter (OM) availability is one important driver of this balance. To assess the genomic architecture of anaerobic N loss and retention across a naturally occurring gradient of OM supply, we analyzed metagenome assemble genomes (MAGs) from seven marine lakes in Palau which ranged from oligotrophic (low OM) to hypereutrophic (high OM). Across this primary productivity gradient, the presence of DNRA (as defined by *nrfAH* abundance), relative to denitrification, increased along with internal OM supply. Complete denitrifiers (i.e., community members capable of reducing NO_2_^-^ all the way to N_2_) were found only in the most energetically rich (i.e., high OM) site. We identified two complete denitrifiers which employed distinct metabolic strategies with one MAG (Arcobacter) being a streamlined, microaerobic mixotroph and the other (Rhodobacter) being a metabolically versatile generalist. We also observed that N_2_O-only reducers (i.e., community members containing *nosZ* but no other relevant NO_2_^-^ reduction pathway genes) all belonged to SAR324, suggesting a niche for these key marine bacteria in N_2_O reduction. Finally, we observed diverse carbon utilization potential distributed across the anaerobic N cycling MAGs and documented additional metabolic flexibility within denitrification and DNRA performing communities. Our results link ecological theory to *in situ* observations while also highlighting the metabolic diversity of microorganisms which drive N loss and retention.

## Introduction

Microbial processes shape aquatic biogeochemistry and, subsequently, pools of critical elemental resources like carbon (C) and nitrogen (N). The range of energetically favorable microbial metabolisms and interactions expands in anoxic environments and at oxic-anoxic interfaces, leading to more complex biogeochemical cycling (Brune et al., 2000). Although a wide range of elements undergo microbially mediated transformations, N is of central interest in aquatic environments due to its foundational role in supporting primary productivity. Under low-oxygen conditions, loss of gaseous N to the atmosphere via the anaerobic microbial processes of denitrification (NO_2_^-^→NO→N_2_O→N_2_) and anaerobic ammonium oxidation (anammox, NO_2_^-^+ NH_4_^+^→N_2_) can lead to N limitation or act as biofilter for N pollution (Du et al., 2019; Kuypers et al., 2018; Paerl, 2018; You et al., 2020), while dissimilatory nitrate reduction to ammonium (DNRA) can retain N (Kraft et al., 2011). Whether N is lost or retained has both local and global-scale consequences. While retention may support further microbial growth (whether to the benefit or detriment of an ecosystem), loss may have a biogeochemically neutral (i.e., as N_2_ gas) or negative impact on global climate (i.e., nitrous oxide, N_2_O).

Despite the importance of this balance between retention and loss, predicting such fluxes is challenging due to complex underlying microbial community dynamics. Whereas anammox predictably produces N_2_, denitrification proceeds via sequential steps and may not reduce NO_2_^-^ all the way to N_2_ (Zhang et al., 2023). Denitrification is often ‘modular,’ with the division of labor spread across denitrifying microbial consortia where individual members have the genetic capability to perform one or two steps of the denitrification pathway (Zhang et al. 2023). Though some organisms are able to perform complete denitrification (reducing inorganic N to N_2_ within a single cell), such organisms are comparatively rare (Pold et al., 2025; Zhang et al., 2023). Without the final step of denitrification (mitigated by nitrous oxide reductase, *nosZ*), a denitrifying microbial community will produce more N_2_O than N_2_. Therefore, the presence of *nosZ* is particularly important as it dictates whether N_2_O is produced or reduced to N_2_. In this way, interacting and competing microbial metabolisms, in concert with ventilation and water mass transport, determine if aquatic ecosystems function as N_2_O sinks (Aho et al., 2023) or sources (Y. Li et al., 2024).

Whether N is retained or lost to the atmosphere, and in what form N is lost, are therefore pivotal to understanding ecosystem function across scales—yet this is dependent upon the ecology and physiology of the microbial communities that sustain these processes, and their collective resource demands. One well documented factor influencing competition dynamics between heterotrophic denitrification and DNRA performing communities is the amount of available organic matter (OM) (Strohm et al., 2007; van den Berg et al., 2016a); in addition to other broad reaching ecological and biogeochemical impacts of OM (Bengtsson et al., 2018; Thomas, 1997; H. Zhang et al., 2021). Previous theoretical work, from both microbial ecological and chemical perspectives, demonstrated that when the supply rate of OM relative to NO_2_^-^ is low, microbial populations carrying out denitrification can outcompete populations carrying out DNRA, resulting in N loss, in line with earlier energetic estimates (Algar & Vallino, 2014; Fadum et al., 2025; Jia et al., 2020). Conversely, when the relative supply rate of OM is high, DNRA becomes more favorable, resulting in N retention. At the same time, OM:NO_x_ supply ratios also affect the architecture of N loss, where lower OM:NO_x_ ratios favor modular versus complete denitrification (Sun et al., 2024). For example, in the open ocean, such modularity appears to be the rule rather than the exception (Zhang et al., 2023).

Here we combine these theoretical microbial ecological frameworks for understanding modular denitrification and the balance between N retention and loss (Sun et al. 2024, Fadum et al. 2025) with new observations within a natural model ecosystem: Palauan marine lakes (Figure 1, Burnett et al., 1989). We leverage the range of biogeochemical conditions found in a series of lakes, particularly in stratified meromictic lakes that are anoxic at depth, to test whether *in situ* microbial community metagenomics follows theoretical predictions, specifically with regards to the distribution of DNRA and denitrification functional potential, as well as the modularity of denitrification. We found close adherence to theory and identified diverse metabolic potential across the nitrite reducing community which included DNRA, on-step denitrification, two-step denitrification, and complete denitrification.

**Figure 1.**
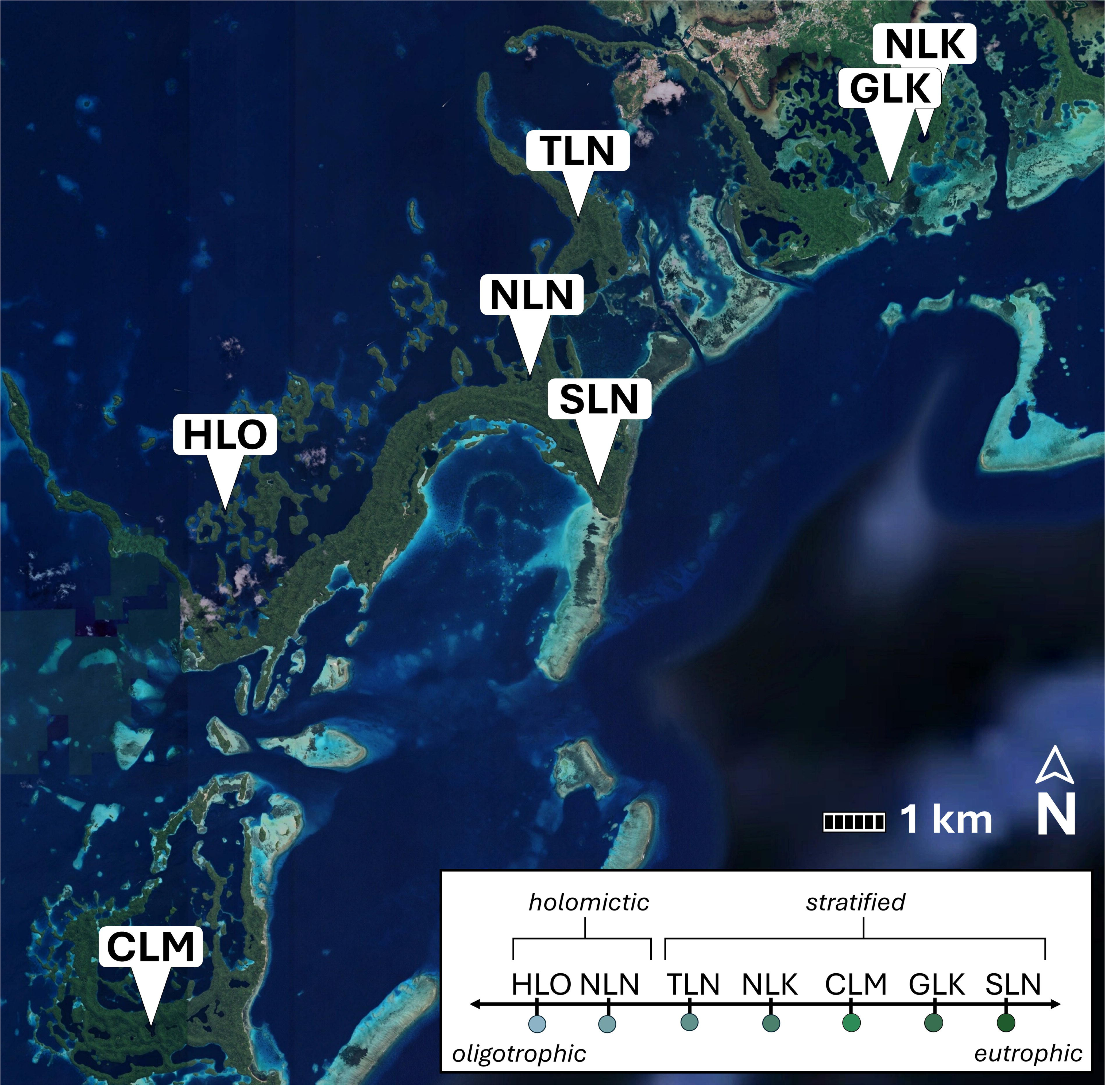
Sampling locations in Palau: Heliofungia Lake (HLO), Ngeruktabel Lake (NLN), Transitional Lake (TLN), Ngermeuangel Lake (NLK), Clear Lake (CLM), Goby Lake (GLK), and Shrimp Lake (SLN). Trophic state ordering (a proxy for putative internal carbon supply) and stratification phenology provided in inset.

## Materials and Methods

### Study system: Palauan Marine Lakes

‘Marine lakes’ are saline (rather than freshwater) lakes located in multiple coastal regions around the world underlain by karst limestone geology, particularly Croatia (Benovic et al., 2000; Dominović et al., 2023), Vietnam (Cerrano et al., 2006), Indonesia (Becking et al., 2015; Purba et al., 2021), and Palau (Colin, 2009; Hamner et al., 1982; Hamner & Hamner, 1998). Formed as global sea levels rose rapidly at the end of the Last Interglacial and flooded inland basins, marine lakes were ‘seeded’ with a variety of marine organisms (from microbes to large organisms), producing a series of ecological (Rapacciuolo et al., 2019) and environmental (Landing et al., 1991; Orem et al., 1991) experiments, gradients, and conditions.

Many of Palau’s marine lakes have been sampled extensively over several decades and their physical, chemical, and biological properties are well constrained (Colin, 2009; Dawson et al., 2001; Hamner & Hamner, 1998; Meyerhof et al., 2016; Rapacciuolo et al., 2019; Wilson et al., 2017). Based on this rich background context, we sequenced metagenomes from previously collected DNA samples (Rapacciuolo et al., 2019; Wilson et al., 2024) in seven marine lakes (Figure 1) at two key depths (Figure 2). Whereas two lakes are holomictic and four are meromictic, TLN is the lone polymictic lake but was stratified at the time of our sampling (Figure 2).

**Figure 2.**
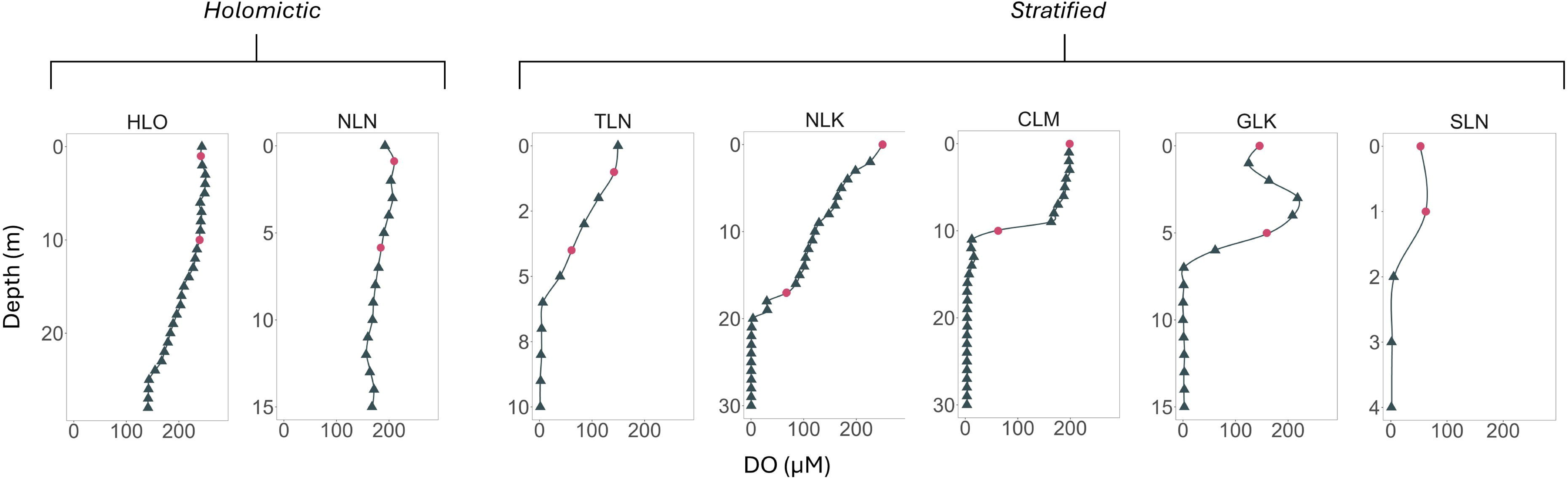
Oxygen profiles in sampled lakes grouped by stratification (water column structure data previously published in Meyerhof et al., 2016 and Wilson et al., 2024). Red circles within profile indicate depth of DNA sample collections.

Palauan marine lakes typically host cosmopolitan marine microbes (SAR11, Flavobacteria, Synechococcus, SAR86, SAR324, SAR406; Meyerhof et al., 2016; Wilson et al., 2024), with variations in composition between lakes (Rapacciuolo et al., 2019), as well as sharp variations with depth (especially in meromictic lakes, Meyerhof et al., 2016). We selected two depths for metagenome sequencing: (1) surface samples collected at 0-1 m depth, and (2) mid-depth samples located above the chemocline in meromictic lakes and at comparable depths in the holomictic lakes (Supplementary Table S1). Across all lakes and depths, water column temperature ranged from 27.4 C to 33.5 C (Wilson et al., 2017).

The seven lakes analyzed here are generally productive in comparison to other marine ecosystems and net autotrophic, with some reaching exceptionally high primary production rates and chlorophyll concentrations (Hamner et al., 1982; Rapacciuolo et al., 2019; Wilson et al., 2017). Holomictic lakes (HLO and NLN) have higher production rates near the surface that decline with depth, while meromictic lakes remain highly productive at the chemocline, thus supplying significant quantities of autochthonous (internal) OM throughout the water column (Wilson et al., 2017). In terms of chlorophyll concentrations, HLO and NLN are typically 10^0^ mg m^-3^, TLN and NLK are 10^0^-10^1^ mg m^-3^, CLM has 10^1^ of mg m^-3^, GLK has 10^2^ of mg m^-3^, and SLN commonly reaches values of 10^3^ mg m^-3^ (Meyerhof et al., 2016; Rapacciuolo et al., 2019). As a result, internal OM loading varies across the seven lakes due to differences in trophic state: holomictic lakes HLO and NLN can be considered oligotrophic, TLN is transitional, NLK and CLM mesotrophic, GLK eutrophic, and SLN hypereutrophic (Hamner et al., 1982; Meyerhof et al., 2016; Orem et al., 1991; Rapacciuolo et al., 2019). For the purposes of our study, we therefore ordered lakes from lowest to highest autochthonous OM loading: HLO, NLN, TLN, NLK, CLM, GLK, SLN (Figure 1).

### Sample collection and DNA extraction

Methods for both sample collection and DNA extraction are detailed in Rapacciulo et al., (2019). Briefly, water samples were collected at the surface and mid-depth (at the chemocline for stratified lakes) in 2013-2015 using a 2.5 L GoFlo bottle (General Oceanics, Miami, FL, USA), then stored in 1 liter polycarbonate bottles in the dark before being filtered through 0.22 µm Durapore PVDF hydrophilic filters (Millipore, Billerica, MA, USA) via peristaltic pump. Filters were frozen in 2 mL Lysing Matrix E tubes (MP Biomedicals, Solon, OH, USA) with 800 µL Sucrose-Tris-EDTA (STE) lysis buffer (750 mM sucrose, 20 mM EDTA, 400 mM NaCl and 50 mM Tris) at −20°C until returned to University of California, Merced, where they were then stored at −80°C until DNA extraction. DNA was extracted from filters following Beman et al., (2012).

### Metagenome sequencing and analysis

DNA samples were sent for metagenome sequencing in the Vincent J. Coates Genome Sequencing Laboratory (GSL) at the University of California, Berkeley (https://qb3.berkeley.edu/facility/genomics/). For each sample, 250 ng of genomic DNA was sheared and libraries were prepared using the KAPA HyperPrep Kit (Kapa Biosystems, Wilmington, MA, USA). Samples were pooled into three lanes and sequenced via 150-cycle paired-end sequencing on the Illumina HiSeq 4000 platform (Illumina Inc., San Diego, CA, USA). Data were demultiplexed by the GSL and reads were filtered and trimmed using BBDuk with the following parameters: maq = 8, maxns = 1, minlen = 40, minlenfraction = 0.6, *k* = 23, hdist = 1, trimq = 12, qtrim = rl. Forward and reverse reads were then merged using PANDASeq (Masella et al., 2012) with default parameters.

Metagenomic data were input into the Functional Mapping and Analysis Pipeline (FMAP; https://github.com/jiwoongbio/FMAP; Kim et al., 2016) and mapped to reference proteins in the KEGG database by using USEARCH and DIAMOND (Buchfink et al., 2015; Edgar, 2010). We used FMAP to determine the abundance of KEGG Orthologs (KO) groups by calculating the number of reads mapped to the KO and normalized by calculating reads per kilobase per million reads (RPKM). Metagenome assembled genomes (MAGs) were assembled using the pipeline developed by Chivian et al., (2023). In brief, reads were trimmed using Trimmomatic (Bolger et al., 2014), assembled using MEGAHIT (Li et al., 2015) and MetaSPAdes (Nurk et al., 2017), and binned using MaxBin, MetaBAT, and CONCOCT (Alneberg et al., 2014; Kang et al., 2015; Wu et al., 2016). Bins were refined and dereplicated using DAS tool and dRep (Olm et al., 2017; Sieber et al., 2018), then annotated using RAST (Aziz et al., 2008). In total, 572 MAGs of >70% completeness and <5% contamination were assembled from 14 metagenomes.

Functional annotation of MAGs was then performed with DRAM (Distilled and Refined Annotation of Metabolism, Shaffer et al., 2020). DRAM predicts amino acid sequences from open read frames using Prodigal (Hyatt et al., 2010) and then searches all identified amino acid sequences against several databases to produce a single file with the highest quality hit from each database, giving the user the presence/absence of each gene. Resulting DRAM files were analyzed and visualized using R (R version 4.5.3, R Core Team, 2026), as were resulting FMAP files.

DRAM annotations were used to remove MAGs which did not contain at least one copy of a NO_2_^-^ reduction pathway gene of interest (Supplementary Table S2). Nitrate (NO_3_^-^) reduction genes (i.e., *nar* and *nap*) were excluded from analysis because competition between DNRA and denitrification occurs at the NO_2_^-^ reduction stage (*nirK* or *nirS* in denitrification and *nrfA* in DNRA). Therefore, NO_3_^-^ reduction is a shared antecedent step for both processes and as such does not provide additional information on competition between NO_2_^-^ reducing organisms (and thus the balance between N loss and retention). DRAM classifications were used to identify additional metabolic capabilities (KEGG orthologies provided in Supplementary Table S2). Given the significant number of different genes associated with carbohydrate-active enzymes (CAZys), peptidases, hydrocarbon degradation, and carbon utilization (Woodcroft designation), we largely focused on broad patterns (diversity, abundance, and presence/absence) more so than the specific gene content of individual MAGs.

## Results

### Community level anaerobic N cycling potential

Before evaluating individual MAGs, we first identified differences in denitrification and DNRA functional potential at the community level using relative gene abundance. We compared relative abundance of *nirK* and *nirS* (denitrification step 1, NO_2_^-^→NO), *norBC* (denitrification step 2, NO→N_2_O), *nosZ* (denitrification step 3, N_2_O→N_2_), and *nrfAH* (DNRA, NO_2_^-^→NH_4_^+^). While differences in relative gene abundances may not reflect differences in biogeochemical rates, this analysis highlighted location-discrete differences in metabolic potential at the community scale, and thus the potential for NO_2_^-^ to be reduced through a loss pathway (denitrification) or a retention pathway (DNRA). Anammox genes were not identified in any of the samples (consistent with previous 16S results; Rapacciuolo et al., 2019).

As expected from oxygen distribution across depths (Figure 2), denitrification genes (*nirK*, *nirS, norBC,* and *nosZ*) and DNRA genes (*nrfAH*) had low abundance at both surface and mid-depths in the holomictic lakes (HLO and NLN) compared to stratified lakes (Figure 3). Within the stratified lakes (TLN, NLK, CLM, GLK, and SLN), surface samples generally had either low abundance or a complete absence of *nrfAH* (Figure 3A). Within chemocline samples from four of the five stratified lakes, all four categories of genes (denitrification steps 1, 2, and 3, and DNRA) were present (Figure 3B). SLN showed a pattern that was opposite the other stratified lakes wherein all four gene categories were identified in the surface sample but *nosZ* was absent at the chemocline. At the chemocline, GLK and SLN had a greater relative abundance of *nrfAH* than the other stratified lakes (Figure 3B).

**Figure 3.**
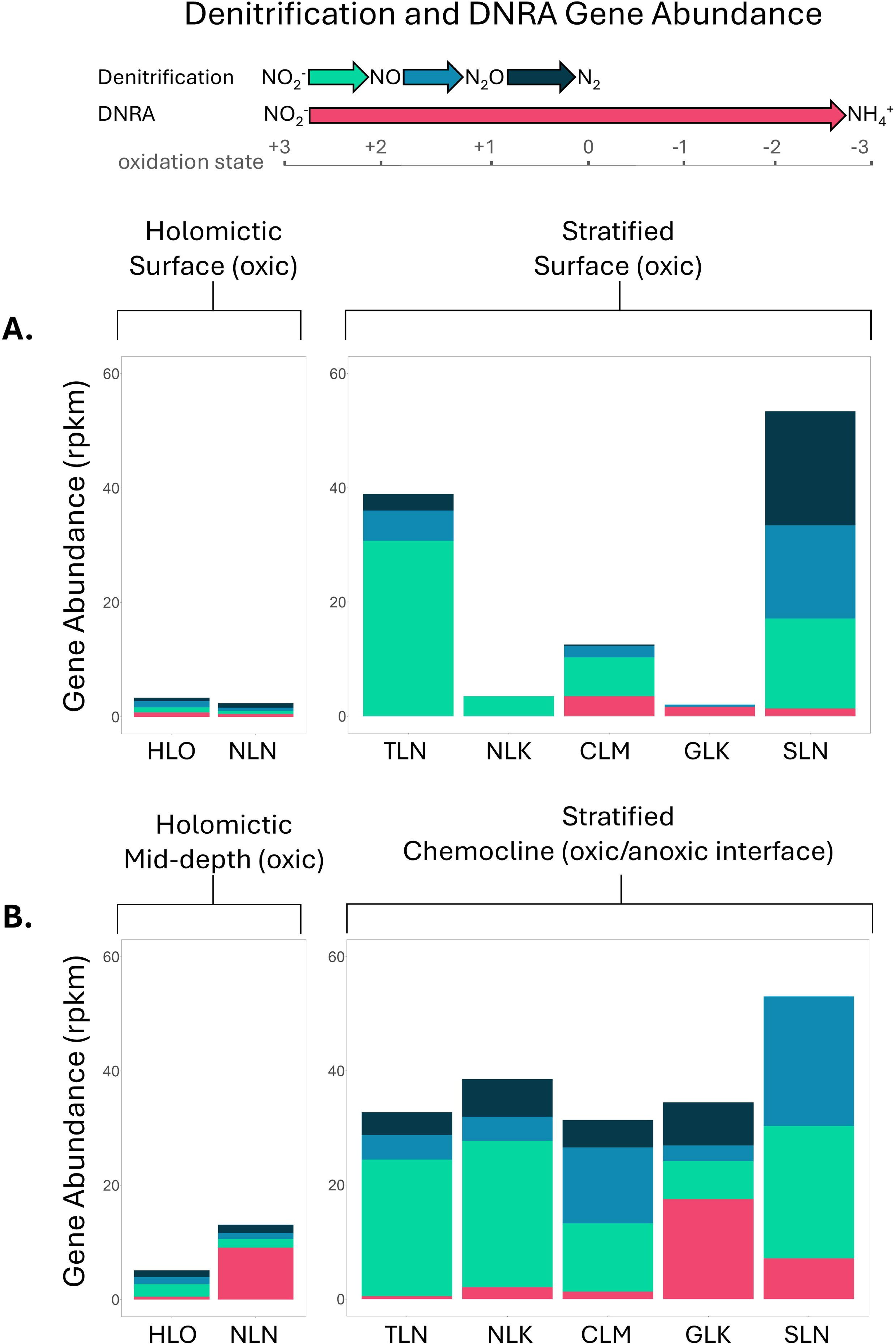
Comparison of total gene abundance of denitrification step 1 (NO_2_^-^→NO, *nirK and nirS*), denitrification step 2 (NO→N_2_O, *norBC*), denitrification step 3 (N_2_O→N_2_, *nosZ*), and DNRA (NO_2_^-^→NH_4_^+^, *nrfAH*) across sampling locations at **A)** the surface and at **B)** mid-depth.

### Distribution of anaerobic N cycling pathways within MAGs across the primary productivity gradient

To provide information on which microbial groups encoded denitrification and/or DNRA, and which genes might be found in combination within a single genome, we identified MAGs which contained at least one of the denitrification or DNRA genes of interest (*nirK* and *nirS, norBC*, *nosZ*, and *nrfAH*). Out of 572 MAGs (see data availability statement for full MAG database), 37 MAGs contained at least one denitrification or DNRA gene (Figure 4). Most MAGs encoded only a single step of denitrification (n=24). Comparatively fewer encoded for two steps of denitrification (n=2), DNRA (n=5), or a combination of denitrification and DNRA (n=4). We also recovered two complete denitrifier MAGs present in highly eutrophic SLN. This analysis underscores the fact that a single MAG may encode for one or more steps of denitrification plus DNRA (or only DNRA). Therefore, moving forward, we refer to groups of MAGs which encode the same patterns of gene(s) as ‘functional types’. MAGs are grouped and color coded by functional type in Supplemental Table S3, which also provides taxonomic information.

**Figure 4.**
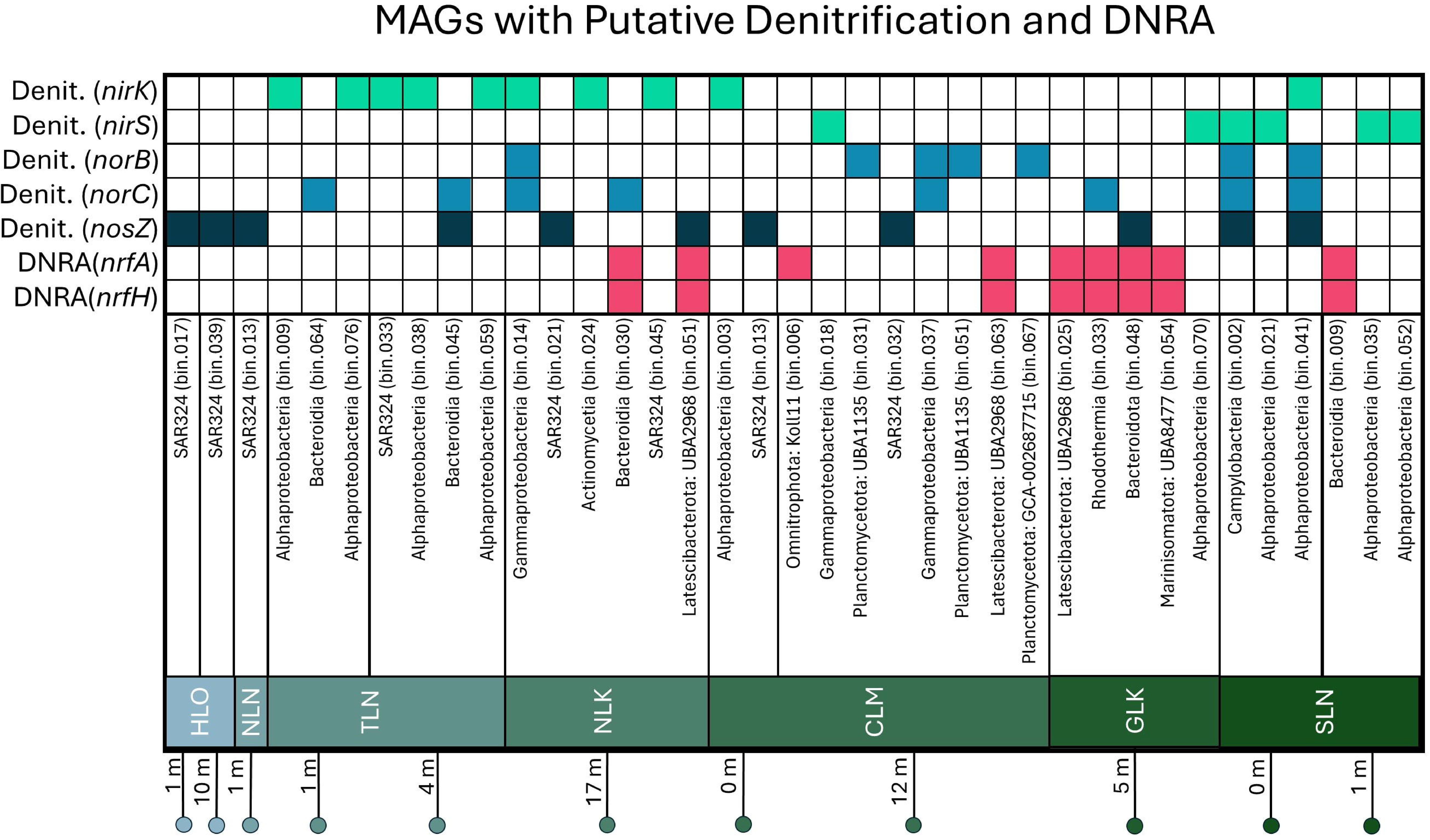
Presence/Absence map of key denitrification and DNRA genes within MAGs containing at least one gene of interest. MAGs identified by class (with phylum also provided for alphanumerically identified taxonomies) and bin number (bin numbers associated with specific lake and sample depth).

In the two well-mixed and oxygenated holomictic lakes (HLO and NLN), we identified denitrification genes within three MAGs, yet all contained only the *nosZ* (nitrous oxide reductase) gene, with no additional denitrification or DNRA genes. These three holomictic lake MAGs were all identified as SAR324 bacteria. Three additional SAR324 MAGs were recovered from two meromictic lakes (17 m depth in NLK and both 0 and 12 m depth in CLM) that likewise contained only *nosZ*. All of these six SAR324 MAGs specifically encoded the clade I *nosZ* as well as several additional metabolic functionalities discussed below.

Of the MAGs containing only *nirK* or *nirS* (nitrite reductase gene), and no additional steps of denitrification or DNRA, *nirK* was identified in eight MAGs in TLN (the transitional lake) at 1 m and at 4 m, NLK (a stratified lake) at 17 m and CLM (also stratified) at 0 m. MAGs containing only *nirS* were identified in CLM at 12 m, GLK at 5 m, and SLN at 1 m (all stratified). The *nirK*-only MAGs and *nirS*-only MAGs were located in distinct sets of lakes with no overlap in their distribution; *nirS* was favored in the more OM rich lakes in comparison with *nirK.* Similarly, there was no taxonomical overlap between *nirK* and *nirS* containing populations, with *nirK* MAGs belong to orders Nitriliruptorales (n=1), Puniceispirillales (n=5), and SAR324 (n=2) and *nirS* MAGs belonging to orders Woeseiales (n=1) and Rhodospirillales (n=4) (Supplementary Table S3).

In contrast with *nirK* and *nirS,* MAGs containing *norBC* (either *norB* or *norC* or both, nitric oxide reductase gene) were less common. One MAG, belonging to family Schleiferiaceae, was identified in TLN at 1 m and contained only *norC.* Another four MAGs were identified in CLM at 12 m. Those containing only *norB* belonged to UBA taxonomies of Planctomycetota and the MAG which contained both *norB* and *norC* was a Gammaproteobacteria in family Thioglobaceae (Supplementary Table S3).

The denitrifier type carrying out just the first two steps of the 3-step pathway (NO_2_ → NO & NO→ N_2_O; *nirK* or *nirS* with *norBC)* was only identified once in NLK at 17 m in a UBA from class Gammaproteobacteria. Denitrifier type NO→ N_2_O & N_2_O → N_2_ (*norBC* with *nosZ*) was also only identified once in TLN at 4 m. This MAG belonged to the same taxonomic group as the MAG which contained only *norC,* from family Schleiferiaceae (genus UBA3442). Interestingly, the full complement of genes for complete denitrification was present within two distinct MAGs from SLN, the most OM rich lake. These two MAGs belonged to families Arcobacteraceae and Rhodobacteraceae and contained *nirS* and *nirK*, respectively, as well as combined *norBC* and *nosZ*.

Compared to denitrification, we did not identify any MAGs containing genes for DNRA (*nrfAH*) in oxygenated holomictic lakes (HLO and NLN) or in the transitional lake (TLN). DNRA was identified in nine MAGs, with one MAG in CLM at 12 m belonging to an uncultivated strain in phylum Omnitrophota that contained only *nrfA*. The remaining MAGs contained combined *nrfAH* and were found in NLK at 17 m, CLM at 12m, GLK at 5 m and SLN at 1 m. DNRA was not identified in any of the MAGs from surface samples. Four of the DNRA-containing MAGs also contained a gene for denitrification. Uncultivated strains from phylums Bacteroidota and Latescibacterota in GLK at 5 m and NLK at 17 m, respectively, also contained *nosZ* in addition to *nrfAH*. DNRA MAGs that also contained *norC* were also identified in GLK at 5m and NLK at 17 m and belonged to UBA3442.

### Carbon utilization pathways

In addition to anaerobic N cycling capacity, we investigated MAG level C use strategies within N loss and retention functional types in order to assess whether different functional types exhibit consistent patterns in their capacity to use different types of OM. We split our analysis into carbohydrate-active enzymes (i.e., CAZys), peptidases, hydrocarbon degradation and complex carbohydrate and polymer degradation (i.e, Woodcroft carbon utilization). Given the diversity and complexity of C use pathways, and our focus on understanding N cycling in this particular study, we chose to assess broad patterns of C use strategies within functional types such as presence/absence and both relative and absolute abundance (Figure 5).

**Figure 5.**
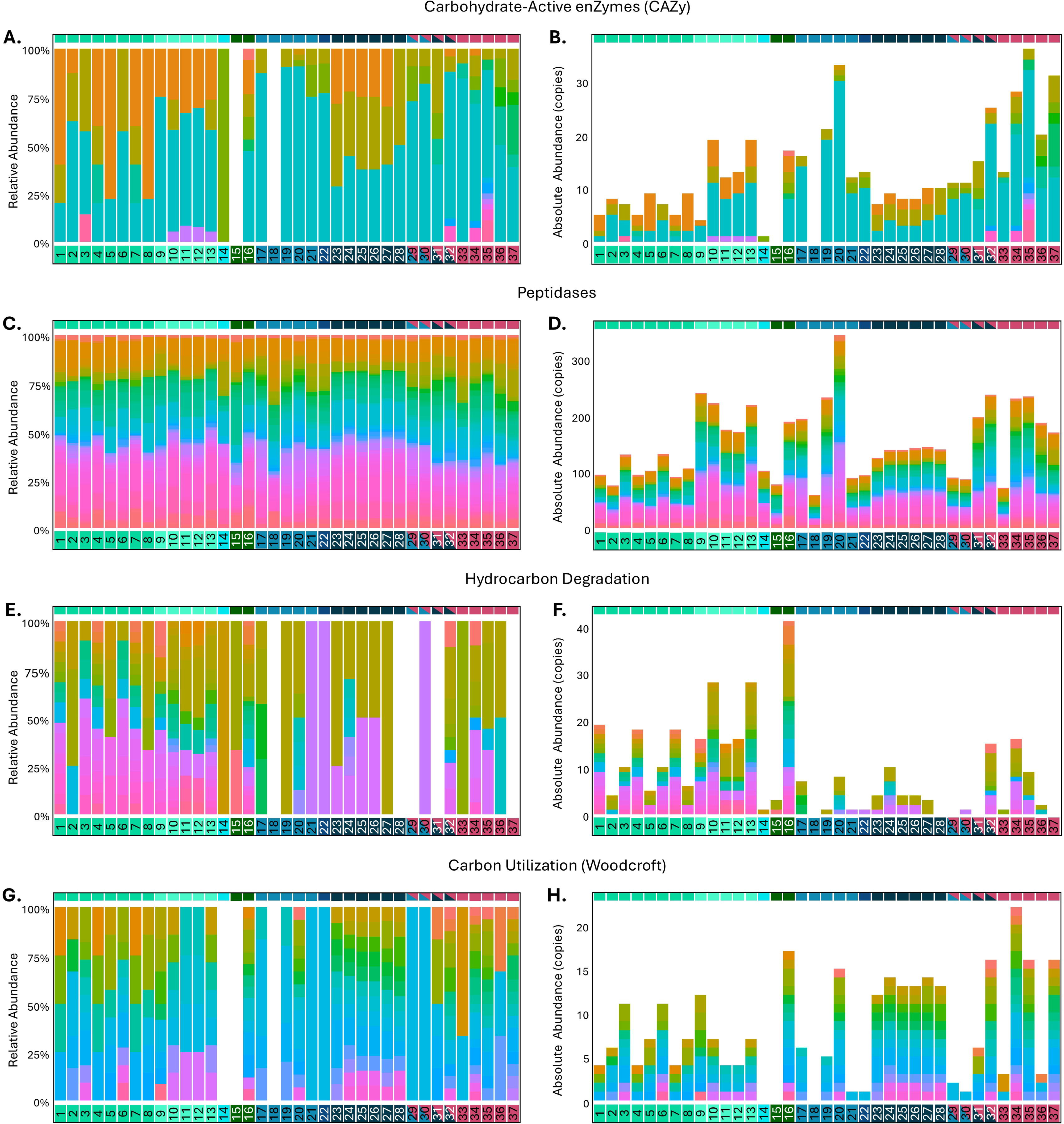
C use pathways within MAGs containing key denitrification and DNRA genes. Pathway types arranged by CAZys (A-B), Peptidases (C-D), Hydrocarbon degradation (E-F) and C utilization (Woodcroft) (G-H). MAGs grouped (and colored) by functional type with x axis color and number corresponding to Table 2.

Of the 432 CAZys identified by DRAM, only 16 were present within the selected functional types. *GT2* (Glycosyltransferase Family 2) was present in nearly all MAGs excluding one of the two-step denitrifier (UBA11654), one complete denitrifier (Arcobacteraceae), and one *norBC* MAG (Thioglobaceae), with the latter two containing no CAZys (Figure 5A-B). In other words, CAZys did not appear to be strongly associated with denitrifier functional types. Several Polysaccharide Lyase genes (*PL1*, *PL8*, *PL10*, *PL11*, *PL22*, *PL33*) were found only in DNRA groups, though were not consistently present throughout all *nrfAH* containing MAGS. Polysaccharide Lyase genes *PL8* and *PL12* were only found in the SAR324 MAG in the *nirK* group and all four Alphaproteobacteria in the *nirS* group, respectively. Similarly, DNRA groups contained (but not universally) Glycoside Hydrolase genes uncommon in other functional types.

We identified 160 different peptidases within the functional types and each MAG contained diverse assemblages of different peptidases. While absolute totals varied across MAGs, there was no consistent pattern with functional types (Figure 5C-D). Conversely, hydrocarbon degradation genes were differentially distributed amongst functional types (Figure 5E-F). Both the *nirK* and *nirS* groups contained many of the identified 44 hydrocarbon degradation genes, as did one of the complete denitrifiers. However, hydrocarbon degradation potential was either comparatively limited or absent in other denitrifying functional types.

Carbon utilization (Woodcroft) did not appear to align with N loss and retention functional types, but did align, to some extent, with taxonomy (Figure 5G-H). For example, similar gene content was observed in SAR324 MAGs, both in the *nosZ* group as well as in the *nirK* and *nirS* groups. These genes were largely associated with galactose degradation, galacturonic acid degradation, and xylose degradation. Though divided between the *norBC*, *norBC* plus *nosZ*, and *norBC* plus DNRA groups, MAGs belonging to family Schleiferiaceae in class Bacteroidia all contained only *galE* (Galactose metabolism). MAGs identified as B15-G4 in phylum Planctomycetota were also similar in their unique combination of containing *galE* and *galM* (Galactose metabolism), and *fucA* and *manA* (Fructose and mannose metabolism). Though not identical across all five MAGs, three of the MAGs identified as family Puniceispirillaceae had identical combinations of *sucP* (sucrose metabolism), *eda* and *kdgK* (Pentose phosphate pathway), and *galM* or *eda* and galM in addition to *galE*, *scrK* (Fructose and mannose metabolism), and *xylA* and *xylB* (Pentose and glucuronate interconversions).

Functional types did not show clear patterns in C use strategy, but instead our results paint a picture of diverse C use potential distributed across the anaerobic N cycling MAGs. Some patterns did emerge with respect to taxonomy. While thorough taxonomic analysis is beyond the scope of the presented study, these results do offer a potential glimpse into C utilization of key N cycling microbial community members.

### Additional metabolic strategies

Similar to the above investigation of C use strategies within N loss and retention functional types (Figure 5), we investigated additional metabolic pathways (Figure 6) to better characterize full functional potential of the denitrifying/DNRA performing microbial consortia. Acetyl-CoA pathway (i.e. carbon monoxide, CO, metabolism) was consistently identified across all nitrite reducing MAGS (*nirK* or *nirS*) as well as all nitrous oxide reducers (*nosZ*). CO metabolism presence was mixed or absent in other functional types. Hydrogenase was uncommon but was encoded in both complete denitrifier MAGs. With regards to metal reduction pathways, arsenate reduction was encoded in all *nirK* MAGs, both complete denitrifiers, and both two-step denitrifiers and either mixed or absent in other functional types. Mercury (II) reduction was rare, appearing only in two of the nitrous oxide reducing SAR324 MAGs.

**Figure 6.**
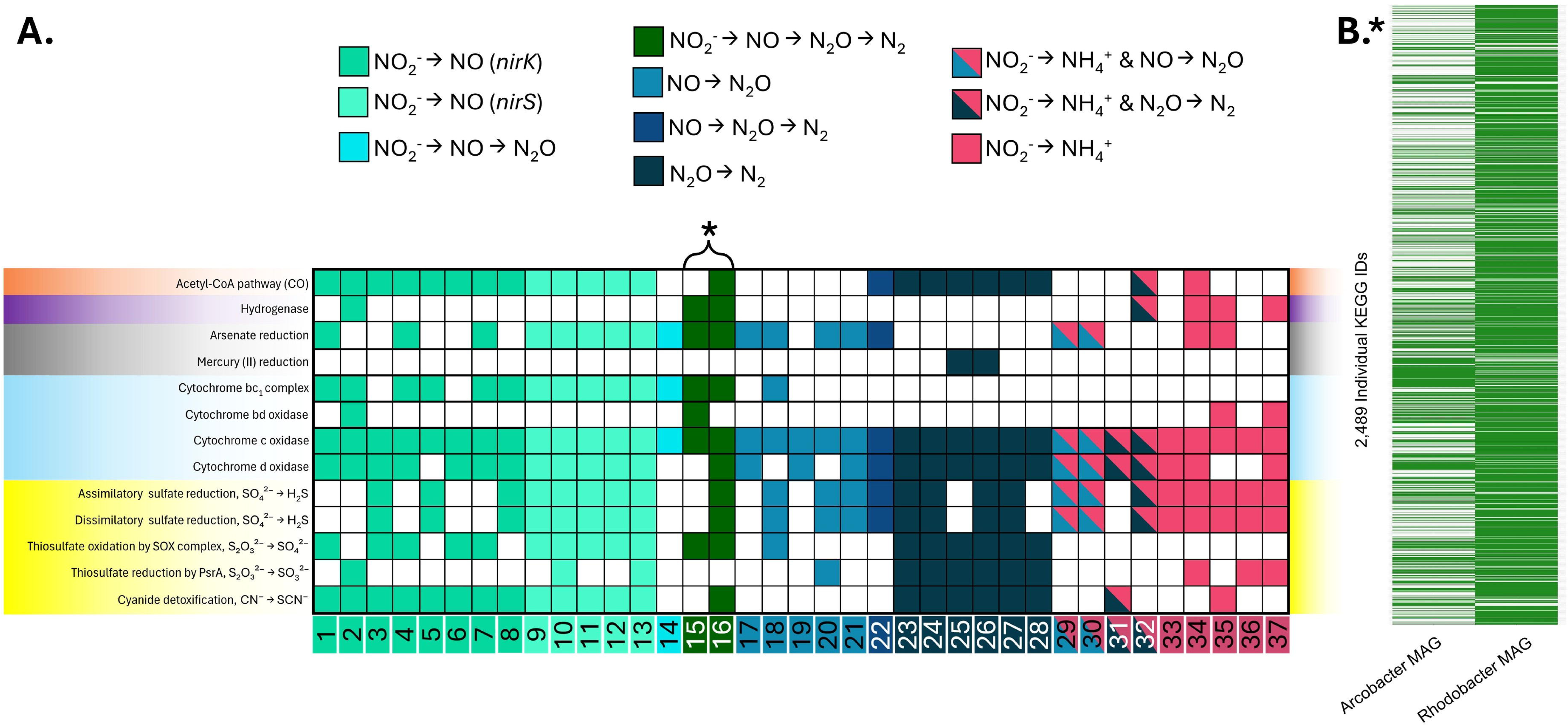
A) Presence/Absence map of additional metabolisms within MAGs containing key denitrification and DNRA genes. MAGs are organized (and colored) by functional type **B)** Heat plot contrasting KEGG presence in the two identified complete denitrifiers. Gene annotations for complete denitrifiers provided in Supplementary Table 4.

Widespread oxygen use potential across all functional types suggests that denitrification and DNRA are likely largely facultative metabolisms in Palauan marine lakes (Figure 6A). Cytochrome c oxidase was ubiquitous across functional types and cytochrome d oxidase was common. Cytochrome bd oxidase was comparatively less common and found only in one *nirK* MAG, one of the two complete denitrifiers, and two of the DNRA-only MAGS. Cytochrome bc_1_ was found in all *nirK* and *nirS* MAGs except those belonging to SAR324. It was similarly absent from all *nosZ* SAR324 MAGs as well as all DNRA MAGs (both DNRA-only and mixed DNRA and denitrification MAGs). Sulfate reduction and thiosulfate oxidoreduction had a mixed distribution and appeared most consistently in *nirS* and *nosZ* MAGs. No sulfur metabolism genes were identified in two-step denitrification (NO_2_^-^→NO→N_2_O). Cyanide detoxification being present in all *nirK*, *nirS*, and *nosZ* MAGs, but otherwise scattered or absent in other functional types (Figure 6A).

### Diverse strategies of complete denitrifiers

The two complete denitrifiers from OM-rich SLN differed in multiple ways despite both containing full denitrification pathways. In addition to containing different NO_2_^-^ reduction genes (Figure 4), the two MAGs had qualitatively different C use strategies (Figure 5) and unique assemblages of alternative metabolisms (Figure 6A) despite occupying the same (rare) niche. The Arcobacter MAG (1,956 predicted genes; 48.8% KEGG-annotated, 75.1% Pfam-annotated, 23.1% unannotated) was notably smaller and more streamlined than the Rhodobacter MAG (4,342 predicted genes; 52.3% KEGG-annotated, 83.5% Pfam-annotated, 14.6% unannotated) (Figure 6B, Supplementary Table S4). Both encode the complete periplasmic denitrification pathway (*napAB→nirK* or *nirS→norBC→nosZ*) as well as clade I *nosZ* with the *nosD* copper chaperone. However, the Arcobacter MAG encodes iron-based cytochrome cd1-type nitrite reductase (*nirS*), whereas the Rhodobacter MAG encodes copper-type nitrite reductase (*nirK*).

The two complete denitrifiers also differed in trace gas oxidation capacities with the Arcobacter MAG encoding no aerobic CODH (*coxL*/*coxM*/*coxS*; KEGG orthologies provided in Supplementary Table S2) or formate dehydrogenase (*fdsG*/*fdsB*/*fdwB*) and the Rhodobacter MAG encoding aerobic CODH (8 subunits total), 5 formate dehydrogenase copies, and 2 alkane monooxygenase copies (*alkB*). Similarly, sulfur cycling was nearly absent in the Arcobacter MAG (Figure 6, Supplementary Table S4). The Arcobacter MAG did not encode any *sox*, *aprAB*, or *dsrAB*. In contrast, the Rhodobacter MAG is likely a modest sulfur cycler with *soxYZ*, sulfide dehydrogenase (*fccB*), sulfate adenylyltransferase (*sat*).

Differences between the Arcobacter MAG and the Rhodobacter MAG with regards to both oxygen affinity and C use further clarify the differences in their metabolic niches. Considering terminal oxidases, the Arcobacter MAG encodes cytochrome cbb3 (*ccoP/ccoQ*; i.e., high O₂ affinity) and cytochrome bd (*cydAB*; i.e., very high O₂ affinity), making it a strict microaerobe. The Rhodobacter MAG encodes cytochrome cbb3 (*ccoN/ccoO/ccoP/ccoQ*) and cytochrome aa3 (*coxA*/*coxB*; i.e., low O₂ affinity), suggesting it is more flexible across oxygen regimes (Figure 6, Supplementary Table S2). With regards to C substrate strategies, the Arcobacter MAG is highly focused and contains genes to encode proline catabolism (13 genes), organic acids (acetate, lactate, C4-dicarboxylates), and peptides (Figure 5) though minimal sugar or lipid catabolism. It contains 77 peptidases and 14 CAZymes. Conversely the Rhodobacter MAG is much more robust in terms of C utilization and peptide degradation, with 218 peptidases, 78 CAZymes, proline (75 genes), all major amino acids, diverse sugars (glucose, xylose, arabinose, inositol, chitin), full beta-oxidation, steroids (11 genes), aromatic compounds including lignin-related substrates and gallotannins (14 genes), urea (*ureABCDEFG*), and phosphonates (C-P lyase phnJ).

These differences in encoded metabolic function describe two complete denitrifiers with largely dissimilar ecological strategies. The Arcobacter MAG is a streamlined, microaerobic Arcobacteraceae mixotroph (likely chemolithoautotrophic via rTCA, supplemented by amino acid and organic acid catabolism) which likely exploits the chemical gradients found at the redox interface. The Rhodobacter MAG is a metabolically versatile Rhodobacteraceae generalist which combines heterotrophy across an exceptionally broad substrate range in addition to autotrophic CO₂ fixation, trace-gas oxidation, and competitive surface-attached behavior.

### Theory-data synthesis

We used a combination of relative gene abundance and MAG functional annotation to identify lake-discrete differences in anaerobic N cycling potential and structure within the microbial community. As expected, denitrification and DNRA gene abundance were low in holomictic lakes, consistent with the absence of an anoxic water column (Figure 3). In the stratified lakes, we observed higher abundances of denitrification and DNRA genes (*nirK*, *nirS*, *norBC*, *nosZ*, and *nrfAH*)—both at the chemocline and at the surface—likely due to exchange between water column layers. In the surface samples, gene abundance was lower than at the chemocline for NLK, CLM, and GLK (Figure 3). Gene abundance at both the surface and chemocline were similar in TLN and SLN (Figure 3). This is likely due to mixing in TLN, which would redistribute chemocline communities throughout the water column, and the steep geochemical gradients present in SLN, where the chemocline sits at just 1 m depth.

MAGs containing at least one DNRA or denitrification gene of interest (totaling 37 MAGs) similarly support microbial community dynamics predicted by theory and modeling (Figure 4). In the holomictic lakes (HLO and NLN), as well as the only transitional lake that periodically stratifies and mixes (TLN), we did not identify any MAGs containing *nrfAH* (the key genes for DNRA). Instead, DNRA was only found in the mesotrophic and eutrophic meromictic lakes—consistent with DNRA’s need for electron donor rich environments (Jia et al., 2020; van den Berg et al., 2015, 2016a). Denitrification was largely modular (i.e., MAGs often contained genes for one or two step). However, we recovered two complete denitrifier MAGs from the OM-rich end member lake that, despite occupying the same niche with regards to NO_2_^-^ reduction, had highly distinctive metabolic capabilities.

## Discussion

DNRA and denitrification are canonically viewed as two pathways in competition for shared resources (NO_2_^-^ and OM). Our observations in Palauan marine lakes highlights one important (though often overlooked) aspect of this competition: the degree to which these two metabolisms may also act in complementary ways, as facultative metabolisms within the same organism. Of the nine MAGs which encoded DNRA, four also contained a gene for one step of denitrification. While this demonstrates the potential for the pervasiveness of dual metabolic capacities, much of what we know about the competition between DNRA and denitrification comes from culture and incubation studies with communities of organisms presumed to be able to perform one function but not both (e.g., Kraft et al., 2011; van den Berg et al., 2015, 2016b, 2017). Dual-pathway nitrite reducers in experimental settings include *Shewanella ioihica* (Yoon et al., 2015), *Intrasporangium calvum* (Vuono et al., 2019), and *Wolinella succinogenes* (DNRA coupled with N_2_O reduction, Simon et al., 2004). However, our observations in Palauan marine lakes suggest that denitrification potential may be more common within DNRA-performing communities than previously assumed. Therefore, future studies specifically using organisms with mixed metabolic capabilities would expand our understanding of the degree to which these two metabolisms operate in competition/coexistence with one another versus their existence in syntropy (such as consortia with *nirK/nirS* modular denitrifiers and *nrfAH*/*norBC* facultative DNRA individuals).

We recovered six *nosZ*-containing SAR324 MAGs from four separate lakes, including two different depths in two of these lakes. This indicates that *nosZ*-only denitrifiers are comparatively common in Palauan marine lakes, particularly in comparison with the open ocean where Boeuf et al., (2021) recovered only one *nosZ*-containing SAR324 MAG from the North Pacific and Zhang et al. (2023) recovered three from open ocean oxygen-deficient zones. Our work appreciably increases the total number of MAGs representative of potentially N_2_O-reducing SAR324 bacteria (all six MAGs were >79% complete and had <3% contamination) and provides additional insight by identifying the additional metabolic capacities and flexibilities of the six *nosZ*-containing SAR324 MAGs (Figures 5 and 6A). All carried multiple subunits of aerobic carbon monoxide (CO) dehydrogenase, indicative of the ability to oxidize CO (Figure 6A). None of the MAGs encoded RuBisCO or genes from other inorganic carbon fixation pathways. This suggests that the six SAR324 MAGs represent obligate heterotrophs rather than chemoautotrophs. Consistent with this idea, all six *nosZ*-containing SAR324 MAGs possessed the *cbb3*-type cytochrome oxidase, which effectively functions under low oxygen conditions.

SAR324 bacteria remain uncultivated and their contribution to ocean biogeochemistry is poorly constrained despite their global distribution. The emerging view is of multiple, metabolically-flexible SAR324 ecotypes adapted to *in situ* conditions (Boeuf et al., 2021; Malfertheiner et al., 2022; Sheik et al., 2014). SAR324 MAGs recovered here were also able to oxidize CO and sulfur (Figure 6A), which appears to be a nearly core feature based on our findings along with earlier work (Boeuf et al., 2021; Malfertheiner et al., 2022; Sheik et al., 2014). The conditions under which these organisms actively reduce N_2_O remains to be determined (whether attached to particles or in response to N_2_O flux from lake sediments). However, significant N_2_O consumption has been documented in oxygenated waters (Rees et al., 2021) and our findings identify SAR324 bacteria as potential N_2_O reducers based on the recovery of multiple MAGs.

Our recovery of two complete denitrifiers is also notable, as it expands the known number of complete marine denitrifier MAGs given the remarkably limited number recovered from the ocean so far (Zhang et al. 2023). Complete denitrification was identified only in the most OM-rich environment (SLN), with modular denitrification being otherwise dominant. This is consistent with the theory that increased OM availability supports more complete denitrification (Sun et al. 2024). One complete denitrifier MAG had a high degree of metabolic flexibility, consistent with geographically broad and ecologically diverse observations of other complete denitrifiers (Pold et al. 2025). However, the other complete denitrifier had a comparatively simple genome. Both denitrifiers contained *nosZ* clade I, consistent with other observations (Roothans et al., 2025). These and other observations from Palauan marine lake detailed above expand our understanding of the diverse metabolic landscape of N cycling in aquatic ecosystems and provides both insights (as well as raises additional questions) on the role of inorganic N loss and retention in the context of a more complete understanding of microbial niche space.

## Data Availability Statement

Metagenomes deposited in BioProject (PRJNA555354).

## Author Contributions

**JMF:** Conceptualization, Writing-original draft, Writing-review & editing, Formal analysis, Visualization

**EJZ**: Conceptualization, Writing-review & editing.

**FG:** Datacuration, Formal analysis

**JMB:** Conceptualization, Data curation, Funding acquisition, Investigation, Writing-original draft, Writing-review & editing

## Acknowledgements

JMF was supported by the Simons Postdoctoral Fellowship in Marine Microbial Ecology (Award #LS-FMME-00993455). EJZ acknowledges the Simons Foundation Early Career Investigator in Aquatic Microbial Ecology and Evolution Award (Award #LS-ECIAMEE-00006631). Sample collection and sequencing were supported by NSF Dimensions of Biodiversity (OCE-1241255, awarded to JMB and Michael Dawson). FG was supported by the NSF CAREER grant (OCE-1555375, awarded to JMB).

