## Supplementary Tables S1-S3 for "Predictable genomic architecture of anaerobic nitrogen loss and retention in marine lakes"

**Supplementary Table S1.** Sampling depths and resulting sequencing data.

| Location | Depth (m) | Toal MAGs | MAGs containing gene(s) of interest | Sequencing output (Mbp) |
|---|---|---|---|---|
| CLM | 0 | 62 | 2 | 16,813 |
| | 12 | 55 | 8 | 16,951 |
| GLK | 0 | 36 | 0 | 14,820 |
| | 5 | 56 | 5 | 17,228 |
| TLN | 1 | 50 | 3 | 13,416 |
| | 4 | 54 | 4 | 15,385 |
| HLO | 1 | 32 | 1 | 25,443 |
| | 10 | 27 | 1 | 12,694 |
| NLN | 1 | 20 | 1 | 12,593 |
| | 6 | 28 | 0 | 10,425 |
| SLN | 0 | 35 | 3 | 15,420 |
| | 1 | 53 | 3 | 15,242 |
| NLK | 0 | 26 | 0 | 13,037 |
| | 17 | 38 | 6 | 14,928 |
| *Total* | | 572 | 37 | 214,395 |

**Supplementary Table S2.** KEGG identifiers for Figure 4 and Figure 6 (excludes Pathway/Metabolism genes not identified in data set)

| Pathway/Metabolism | KEGG Orthology | Gene |
|---|---|---|
| DNRA | K03385 | nrfA |
| DNRA | K15876 | nrfH |
| Denitrification | K00368 | nirK |
| Denitrification | K15864 | nirS |
| Denitrification | K04561 | norB |
| Denitrification | K02305 | norC |
| Denitrification | K00376 | nosZ |
| CO dehydrogenase | K03520 | coxL, cutL |
| CO dehydrogenase | K03519 | coxM, cutM |
| CO dehydrogenase | K03518 | coxS |
| CO dehydrogenase | K00196 | cooF |
| Hydrogenase | K05586 | hoxE |
| Hydrogenase | K18005/ K05587 | hoxF |
| Hydrogenase | K00436 | hoxH |
| Hydrogenase | K18006 | hoxU |
| Hydrogenase | K18007 | hoxY |
| Hydrogenase | K18330 | hndA |
| Hydrogenase | K17992 | hndB |

| | | |
|---|---|---|
| Hydrogenase | K18332 | hndD |
| Hydrogenase | K23548 | hupU |
| Hydrogenase | K23549 | hupV |
| Hydrogenase | K00441 | frhB |
| Hydrogenase | K18023 | mbhJ |
| Arsonate reduction | EC:1.20.4.1/ K00537 | arsC |
| Mercury (II) reduction | EC:1.16.1.1/ K00520 | merA |
| Cytochrome $bc_1$ complex | K00411 | UQCRFS1 |
| Cytochrome $bc_1$ complex | K00412 | CYC1 |
| Cytochrome $bc_1$ complex | K00413 | CYTB |
| Cytochrome $bc_1$ complex | K00410 | fbcH |
| Cytochrome $bc_1$ complex | K03887 | qcrB |
| Cytochrome bd oxidase | K00425 | cydA |
| Cytochrome bd oxidase | K00426 | cydB |
| Cytochrome c oxidase | K02257 | COX10 |
| Cytochrome c oxidase | K02258 | COX11 |
| Cytochrome c oxidase | K02259 | COX15 |
| Cytochrome c oxidase | K00404 | ccoN |
| Cytochrome c oxidase | K15862 | ccoNO |
| Cytochrome c oxidase | K00405 | ccoO |
| Cytochrome c oxidase | K00406 | ccoP |
| Cytochrome c oxidase | K00407 | ccoQ |
| Cytochrome c oxidase | K02274 | coxA |
| Cytochrome c oxidase | K02275 | coxB |
| Cytochrome c oxidase | K02276 | coxC |
| Cytochrome c oxidase | K02277 | coxD |
| Cytochrome d oxidase | K00937 | ppk1 |
| Assimilatory sulfate reduction | K00860 | cysC |
| Assimilatory/Dissimilatory sulfate reduction | K00957 | cysD |
| Assimilatory sulfate reduction | K00390 | cysH |
| Assimilatory sulfate reduction | K00381 | cysI |
| Assimilatory sulfate reduction | K00956 | cysN |
| Assimilatory sulfate reduction | K00955 | cysNC |
| Assimilatory/Dissimilatory sulfate reduction | K00958 | sat |
| Assimilatory sulfate reduction | K00392 | sir |
| Dissimilatory sulfate reduction | K00394 | aprA |
| Dissimilatory sulfate reduction | K00395 | aprB |
| Dissimilatory sulfate reduction | K11180 | dsrA |
| Dissimilatory sulfate reduction | K11181 | dsrB |
| Thiosulfate oxidation by SOX complex | K17226 | soxY |
| Thiosulfate oxidation by SOX complex | K17222 | soxA |
| Thiosulfate oxidation by SOX complex | K17224 | soxB |
| Thiosulfate oxidation by SOX complex | K17225 | soxC |
| Thiosulfate oxidation by SOX complex | K22622 | soxD |
| Thiosulfate oxidation by SOX complex | K17223 | soxX |
| Thiosulfate oxidation by SOX complex | K17227 | soxZ |
| Thiosulfate oxidation by PsrA | K08352 | phsA, psrA |
| Cyanide detoxification | K01011 | TST, MPST, sseA |

**Supplementary Table S3.** Taxonomy of MAGs (all Domain Bacteria) with a key DNRA and/or denitrification gene of interest. Row number corresponds with Figure 5.

| | Category | Lake | z (m) | Bin | Phylum | Class | Order | Family | Genus | Species |
|---|---|---|---|---|---|---|---|---|---|---|
| 1 | $NO_2^- \rightarrow NO$ (*nirK*) | CLM | 0 | bin.003 | Pseudomonadota | Alphaproteobacteria | Puniceispirillales | Puniceispirillaceae | | |
| 2 | $NO_2^- \rightarrow NO$ (*nirK*) | NLK | 17 | bin.024 | Actinomycetota | Actinomycetia | Nitriliruptorales | Nitriliruptoraceae | CSBr16-57R1 | |
| 3 | $NO_2^- \rightarrow NO$ (*nirK*) | NLK | 17 | bin.045 | SAR324 | SAR324 | SAR324 | NAC60-12 | JCVI-SCAAA005 | JCVI-SCAAA005 sp011522845 |
| 4 | $NO_2^- \rightarrow NO$ (*nirK*) | TLN | 1 | bin.009 | Pseudomonadota | Alphaproteobacteria | Puniceispirillales | Puniceispirillaceae | JADHLK01 | |
| 5 | $NO_2^- \rightarrow NO$ (*nirK*) | TLN | 1 | bin.076 | Pseudomonadota | Alphaproteobacteria | Puniceispirillales | Puniceispirillaceae | | |
| 6 | $NO_2^- \rightarrow NO$ (*nirK*) | TLN | 4 | bin.033 | SAR324 | SAR324 | SAR324 | NAC60-12 | JCVI-SCAAA005 | JCVI-SCAAA005 sp011522845 |
| 7 | $NO_2^- \rightarrow NO$ (*nirK*) | TLN | 4 | bin.038 | Pseudomonadota | Alphaproteobacteria | Puniceispirillales | Puniceispirillaceae | | |
| 8 | $NO_2^- \rightarrow NO$ (*nirK*) | TLN | 4 | bin.059 | Pseudomonadota | Alphaproteobacteria | Puniceispirillales | Puniceispirillaceae | | |
| 9 | $NO_2^- \rightarrow NO$ (*nirS*) | CLM | 12 | bin.018 | Pseudomonadota | Gammaproteobacteria | Woeseiales | Woeseiaceae | SZUA-117 | |
| 10 | $NO_2^- \rightarrow NO$ (*nirS*) | GLK | 5 | bin.070 | Pseudomonadota | Alphaproteobacteria | Rhodospirillales | Casp-alpha2 | TMED8 | |
| 11 | $NO_2^- \rightarrow NO$ (*nirS*) | SLN | 0 | bin.021 | Pseudomonadota | Alphaproteobacteria | Rhodospirillales | Casp-alpha2 | UBA4479 | |
| 12 | $NO_2^- \rightarrow NO$ (*nirS*) | SLN | 1 | bin.035 | Pseudomonadota | Alphaproteobacteria | Rhodospirillales | Casp-alpha2 | UBA4479 | |
| 13 | $NO_2^- \rightarrow NO$ (*nirS*) | SLN | 1 | bin.052 | Pseudomonadota | Alphaproteobacteria | Rhodospirillales | Casp-alpha2 | TMED8 | |
| 14 | $NO_2^- \rightarrow NO \rightarrow N_2O$ | NLK | 17 | bin.014 | Pseudomonadota | Gammaproteobacteria | UBA11654 | UBA11654 | UBA11654 | |
| 15 | $NO_2^- \rightarrow NO \rightarrow N_2O \rightarrow N_2$ | SLN | 0 | bin.002 | Campylobacterota | Campylobacteria | Campylobacterales | Arcobacteraceae | | |
| 16 | $NO_2^- \rightarrow NO \rightarrow N_2O \rightarrow N_2$ | SLN | 0 | bin.041 | Pseudomonadota | Alphaproteobacteria | Rhodobacterales | Rhodobacteraceae | Pseudoprimorskyibacter | |
| 17 | $NO \rightarrow N_2O$ | CLM | 12 | bin.031 | Planctomycetota | UBA1135 | B15-G4 | B15-G4 | | |
| 18 | $NO \rightarrow N_2O$ | CLM | 12 | bin.037 | Pseudomonadota | Gammaproteobacteria | PS1 | Thioglobaceae | | |
| 19 | $NO \rightarrow N_2O$ | CLM | 12 | bin.051 | Planctomycetota | UBA1135 | B15-G4 | B15-G4 | | |
| 20 | $NO \rightarrow N_2O$ | CLM | 12 | bin.067 | Planctomycetota | GCA-002687715 | GCA-002687715 | GCA-002687715 | | |
| 21 | $NO \rightarrow N_2O$ | TLN | 1 | bin.064 | Bacteroidota | Bacteroidia | Flavobacteriales | Schleiferiaceae | UBA3442 | |
| 22 | $NO \rightarrow N_2O \rightarrow N_2$ | TLN | 4 | bin.045 | Bacteroidota | Bacteroidia | Flavobacteriales | Schleiferiaceae | UBA3442 | |
| 23 | $N_2O \rightarrow N_2$ | CLM | 0 | bin.013 | SAR324 | SAR324 | SAR324 | NAC60-12 | UBA1014 | UBA1014 sp001469005 |
| 24 | $N_2O \rightarrow N_2$ | CLM | 12 | bin.032 | SAR324 | SAR324 | SAR324 | NAC60-12 | UBA1014 | UBA1014 sp001469005 |
| 25 | $N_2O \rightarrow N_2$ | HLO | 1 | bin.017 | SAR324 | SAR324 | SAR324 | NAC60-12 | UBA1014 | UBA1014 sp001469005 |
| 26 | $N_2O \rightarrow N_2$ | HLO | 10 | bin.039 | SAR324 | SAR324 | SAR324 | NAC60-12 | UBA1014 | UBA1014 sp001469005 |
| 27 | $N_2O \rightarrow N_2$ | NLK | 17 | bin.021 | SAR324 | SAR324 | SAR324 | NAC60-12 | UBA1014 | UBA1014 sp001469005 |
| 28 | $N_2O \rightarrow N_2$ | NLN | 1 | bin.013 | SAR324 | SAR324 | SAR324 | NAC60-12 | UBA1014 | UBA1014 sp001469005 |
| 29 | $NO_2^- \rightarrow NH_4^+$ & $NO \rightarrow N_2O$ | GLK | 5 | bin.033 | Bacteroidota | Bacteroidia | Flavobacteriales | Schleiferiaceae | UBA3442 | |
| 30 | $NO_2^- \rightarrow NH_4^+$ & $NO \rightarrow N_2O$ | NLK | 17 | bin.030 | Bacteroidota | Bacteroidia | Flavobacteriales | Schleiferiaceae | UBA3442 | |
| 31 | $NO_2^- \rightarrow NH_4^+$ & $N_2O \rightarrow N_2$ | GLK | 5 | bin.048 | Bacteroidota | Rhodothermia | Rhodothermales | UBA10348 | JAAZVD01 | |
| 32 | $NO_2^- \rightarrow NH_4^+$ & $N_2O \rightarrow N_2$ | NLK | 17 | bin.051 | Latescibacterota | UBA2968 | UBA8231 | UBA8231 | UBA12574 | |
| 33 | $NO_2^- \rightarrow NH_4^+$ | CLM | 12 | bin.006 | Omnitrophota | Koll11 | UBA10015 | GCA-002753745 | | |
| 34 | $NO_2^- \rightarrow NH_4^+$ | CLM | 12 | bin.063 | Latescibacterota | UBA2968 | UBA8231 | UBA8231 | UBA12574 | |
| 35 | $NO_2^- \rightarrow NH_4^+$ | GLK | 5 | bin.025 | Latescibacterota | UBA2968 | UBA2968 | UBA2968 | JABIFK01 | |
| 36 | $NO_2^- \rightarrow NH_4^+$ | GLK | 5 | bin.054 | Marinisomatota | UBA8477 | UBA8477 | UBA8477 | JABMPR01 | |
| 37 | $NO_2^- \rightarrow NH_4^+$ | SLN | 1 | bin.009 | Bacteroidota | Bacteroidia | Bacteroidales | GCA-2748055 | M55B112 | |
